# TropicalfruitLLM 1.0: An evidence-grounded large language model for tropical fruit biology and breeding

**DOI:** 10.64898/2026.12.13.773629

**Authors:** Yibo Bai, Chaochao Li, Wei Zhang, Zeyuan Liu, Xiangnian Su, Meng Li, Xiaoning Zhang, Guichen Ban, Zhiguo Dang, Junhu He, Shun Song, Yongfeng Zhou, Yeyuan Chen, Xinmin Tian, Jianfeng Huang

## Abstract

Research on tropical fruit crops spans systematics, genetics and breeding, cultivation, disease management, stress physiology, fruit quality, and postharvest biology. However, relevant evidence is widely dispersed across journal articles, books, technical standards, and agronomic resources, making it difficult to retrieve, integrate, and compare knowledge across species using conventional keyword-based approaches. Domain-specific large language models, combined with structured knowledge databases, offer a promising means of transforming these fragmented resources into accessible and traceable knowledge. Here, we developed TropicalfruitLLM, a domain-specific large language model covering 13 tropical fruit crops. Its training corpus comprises 31,989 publications and 356 books, supplemented with technical standards and agronomic resources, processed through a unified quality-control and data-mixing pipeline. Based on Qwen3.5-27B, the model underwent continual pre-training and supervised fine-tuning with approximately 200,000 high-quality question–answer pairs. A three-level question system was established to evaluate basic knowledge, comprehensive synthesis, and advanced reasoning across key research topics. In parallel, we constructed a tropical fruit knowledge database integrating bibliographic, taxonomic, genetic, phenotypic, environmental, cultivation, and evidence-provenance information with semantic vectors. This study aims to establish an integrated artificial intelligence framework for organizing, retrieving, and synthesizing tropical fruit knowledge. By combining domain-adapted language modeling with structured, provenance-aware knowledge management, the proposed framework converts dispersed resources into a searchable, traceable, and continuously updateable knowledge infrastructure. TropicalfruitLLM is expected to support scientific question answering, evidence-based production decisions, and cross-species knowledge transfer, thereby accelerating research and technological innovation in tropical fruit science.

## Introduction

Tropical and subtropical fruit crops make major contributions to food diversity, human nutrition, agricultural trade, and rural livelihoods. They supply carbohydrates, dietary fiber, vitamins, minerals, and diverse secondary metabolites, while supporting fresh-fruit, processing, tourism, and export industries. Their production is increasingly influenced by climate variability, emerging diseases, water limitation, temperature extremes, land-use change, and stricter requirements for quality and food safety. Addressing these pressures requires the integration of knowledge from taxonomy, genetics, breeding, physiology, pathology, cultivation, postharvest biology, and supply-chain management rather than isolated analysis within a single discipline (Lam et al., 2024; Peng and Rajjou, 2024; Simon et al., 2024).

Knowledge organization is particularly difficult in tropical fruit science. The crops commonly grouped under the term tropical fruit are distributed across distant angiosperm lineages and display contrasting reproductive systems, tree architectures, developmental cycles, and environmental adaptations. Many are perennial woody species with long juvenile periods and strong genotype-by-environment interactions, which slow conventional experimentation and make results highly dependent on cultivar, location, season, developmental stage, and management regime. In addition, the maturity of genomic and molecular resources differs markedly among crops. A relatively well-studied species may have chromosome-level genomes, multi-omics datasets, genetic maps, and extensive disease literature, whereas a regionally important crop may be represented mainly by agronomic observations, local books, or technical reports. Cross-species genome language modeling nevertheless suggests that shared sequence representations can support prediction and transfer in under-researched plant species (Mendoza-Revilla et al., 2024).

The available evidence is also fragmented by publication format and terminology. Research findings appear in journal articles, monographs, dissertations, technical standards, extension documents, and production manuals. The same crop, cultivar, trait, pathogen, or physiological process may be described using different common names, historical taxonomic names, abbreviations, or language-specific expressions. Conventional databases are valuable when users know an exact gene identifier, species name, or controlled keyword, but they are less effective for questions that combine several conditions, such as identifying candidate mechanisms that link water deficit, fruit set, and quality in a particular cultivar. Researchers must therefore search multiple sources, reconcile terminology, judge evidence quality, and reconstruct relationships manually, making comprehensive synthesis time-consuming and difficult to reproduce.

Large language models offer a potential interface for converting this dispersed evidence into accessible scientific knowledge (Lin et al., 2022; Gilson et al., 2023; Moor et al., 2023; Thirunavukarasu et al., 2023; Lam et al., 2024; Peng and Rajjou, 2024; Simon et al., 2024). Their capacity for natural-language interaction, summarization, and multi-step reasoning could help researchers compare findings, identify relevant genes or traits, formulate hypotheses, and retrieve management information. However, general-purpose models are trained predominantly on broad web and text corpora rather than carefully curated tropical fruit resources. They may provide fluent answers while confusing related species, transferring evidence without acknowledging biological distance, overlooking experimental conditions, or generating unsupported citations. These limitations are especially consequential in agriculture, where recommendations may depend on cultivar, phenological stage, climate, pathogen population, and local regulation. Genomics benchmarks have likewise shown that even strong general models can fail particular professional tasks unless they are connected to specialized databases or tools (Alkaissi and McFarlane, 2023; Farquhar et al., 2024; Shang et al., 2025; Wu et al., 2026).

Recent plant-domain models demonstrate that specialized data and external knowledge can mitigate some of these limitations, consistent with results from scientific and biomedical domain language models (Lee et al., 2020; Gu et al., 2022; Luo et al., 2022). PlantGPT compiled more than 60,000 Arabidopsis articles into a vector database and combined retrieval-augmented generation with fine-tuning based on phenotype-gene and gene-function data (Zhang et al., 2025). Its results showed that domain retrieval and targeted linguistic supervision can improve answers to functional-genomics questions and reduce reliance on unsupported parametric knowledge. SeedLLM Rice expanded this strategy by continually pre-training a crop-specific model, constructing a human-designed benchmark, and integrating a rice biological knowledge graph containing genome annotations and large-scale transcriptomic and proteomic evidence (Yang et al., 2025). The study demonstrated the importance of structured knowledge and human evaluation when questions require the fusion of textual and multi-omics data. Agricultural knowledge-graph research further indicates that LLM-based entity and relation extraction can organize fragmented technical information into expandable domain structures (Wang and Zhao, 2024).

These advances provide a foundation for fruit-crop modeling but do not directly resolve the multi-species setting. Arabidopsis and rice models focus on a single, resource-rich species with established identifiers and mature public databases. A tropical fruit model must learn from multiple phylogenetically distant crops while coping with pronounced imbalance in both resource volume and evidence type. Directly pooling all documents risks allowing high-resource crops to dominate training, while independently training a model for every crop would duplicate effort and limit transfer of shared knowledge about flowering, stress responses, disease resistance, and fruit-quality regulation. A useful multi-crop system must therefore balance species-specific fidelity with the controlled transfer of conserved biological principles, as illustrated by plant genome foundation models trained across dozens of species (Mendoza-Revilla et al., 2024).

Evidence provenance is equally important. Scientific users need to distinguish directly reported findings from model interpretation, cross-study synthesis, and cross-species inference. A credible system should identify the crop and experimental context associated with each claim, retrieve supporting passages, preserve links to the original source, and disclose when evidence is incomplete or conflicting. This requirement makes the knowledge database a core component of the modeling framework rather than a secondary storage layer. Bibliographic metadata, normalized terminology, text passages, biological entities, relationships, semantic vectors, quality status, and database versions must be connected so that generated answers can be inspected and updated as new knowledge becomes available (Wilkinson et al., 2016; Sansone et al., 2019; Hogan et al., 2021; Howe et al., 2021; Tello-Ruiz et al., 2021; Wang and Zhao, 2024; Shang et al., 2025). Domain-specific agricultural evaluation also shows that model choice, prompt strategy, topic, and difficulty level can significantly affect question-answering accuracy and consistency (Eldem and Eldem, 2026).

Multimodal agricultural models such as AgroGPT additionally demonstrate the value of expert instruction tuning for linking visual crop evidence with domain dialogue, indicating a future route for integrating fruit, disease, and stress imagery into specialized assistants (Talaviya et al., 2020). Here, we present TropicalfruitLLM, a unified framework for 13 representative tropical and subtropical fruit crops: avocado, sugar apple, pineapple, dragon fruit, passion fruit, guava, durian, mango, cashew, lychee, longan, rambutan, and wampee. The workflow combines multi-source corpus construction, continual pre-training of Qwen3.5-27B, supervised fine-tuning with hierarchical question-answer data, and three-pillar evaluation of domain capability, general capability, and response quality. A companion knowledge database supports lexical and semantic retrieval, evidence tracing, structured entity representation, and future knowledge-graph expansion. This study describes the model-development framework, taxonomic and resource coverage, question hierarchy, and database-construction strategy, establishing a technical basis for evidence-grounded scientific question answering and cross-species knowledge integration in tropical fruit research.

## Results

### 2.1 Knowledge scope and development framework of TropicalfruitLLM

TropicalfruitLLM centers on 13 fruit crops and organizes domain capability around five major research and production scenarios (Figure 1A). The growth and development module covers germination, vegetative growth, flowering, fruit set, fruit development, and ripening. The disease module addresses pathogen identification, symptom diagnosis, resistance mechanisms, and integrated management. Water and chilling stress modules describe physiological, molecular, and phenotypic responses to adverse environments. The fruit-quality module covers color, sweetness, texture, nutritional composition, and their regulation. This design retains species-specific knowledge while connecting transferable biological processes through shared themes.

**Figure 1.**
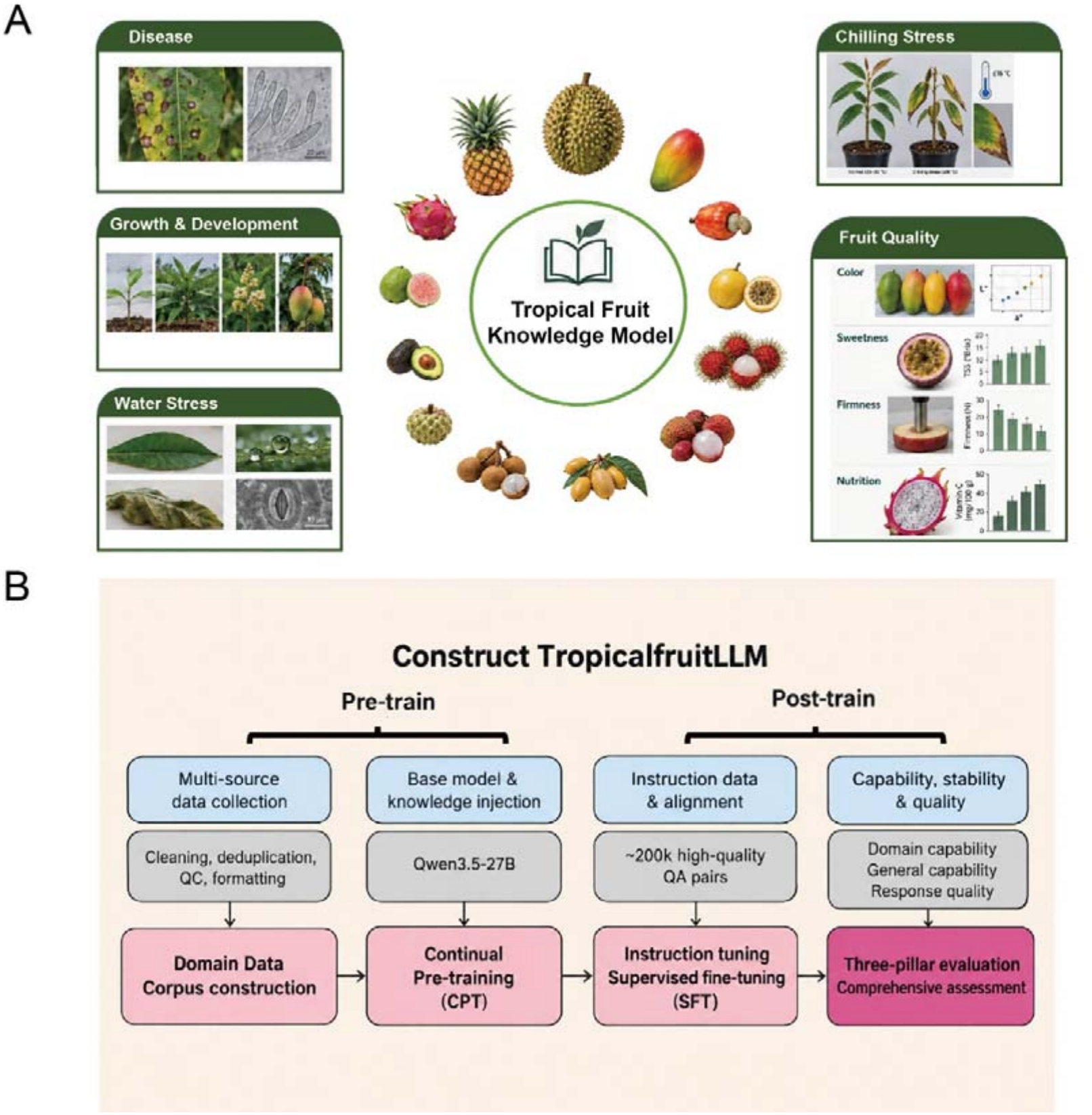
Overview and development workflow of TropicalfruitLLM. **(A)** Conceptual overview of the tropical fruit knowledge model, covering 13 fruit species and major research domains, including diseases, growth and development, water and chilling stresses, and fruit quality. **(B)** Development and evaluation workflow of TropicalfruitLLM. Multi-source domain data were collected, cleaned, deduplicated, quality controlled, and integrated into a balanced corpus. A general-purpose base model was subsequently adapted through continual pre-training (CPT) and supervised fine-tuning (SFT) using high-quality instruction data. The resulting model was evaluated in terms of domain-specific capability, general capability, and response quality.

Model development followed four stages (Figure 1B). First, publications, books, technical standards, and agronomic resources were collected and processed through cleaning, deduplication, quality control, format normalization, and species-balanced mixing. Second, continual pre-training of Qwen3.5-27B was used to inject tropical fruit terminology and domain knowledge. Third, approximately 200,000 high-quality question-answer pairs were used for supervised fine-tuning to align domain knowledge, instruction following, and response style, producing TropicalfruitLLM. Fourth, a three-pillar evaluation framework assessed domain capability, general capability, and response quality, while also examining capability, stability, and overall quality.

### 2.2 Resource composition and taxonomic coverage of 13 fruit crops

The dataset spans magnoliids, monocots, and eudicots and includes 13 crops from nine botanical families (Figure 2A). Magnoliids are represented by avocado (Lauraceae) (Yang et al., 2024) and sugar apple (Annonaceae) (Tang et al., 2023); monocots by pineapple (Bromeliaceae) (Feng et al., 2024); and eudicots by dragon fruit (Cactaceae) (Chen et al., 2025), passion fruit (Passifloraceae) (Xia et al., 2021), guava (Myrtaceae) (Feng et al., 2021), durian (Malvaceae) (Li et al., 2024), mango (Ahmad et al., 2025) and cashew (Anacardiaceae) (Savadi et al., 2022), lychee (Hu et al., 2022), longan (Zhao et al., 2026), and rambutan (Sapindaceae) (Zhang et al., 2021), and wampee (Rutaceae) (Lu et al., 2026). The collection includes major fresh fruits, processing crops, and regionally important specialty crops, providing a basis for knowledge transfer across phylogenetic distances.

**Figure 2.**
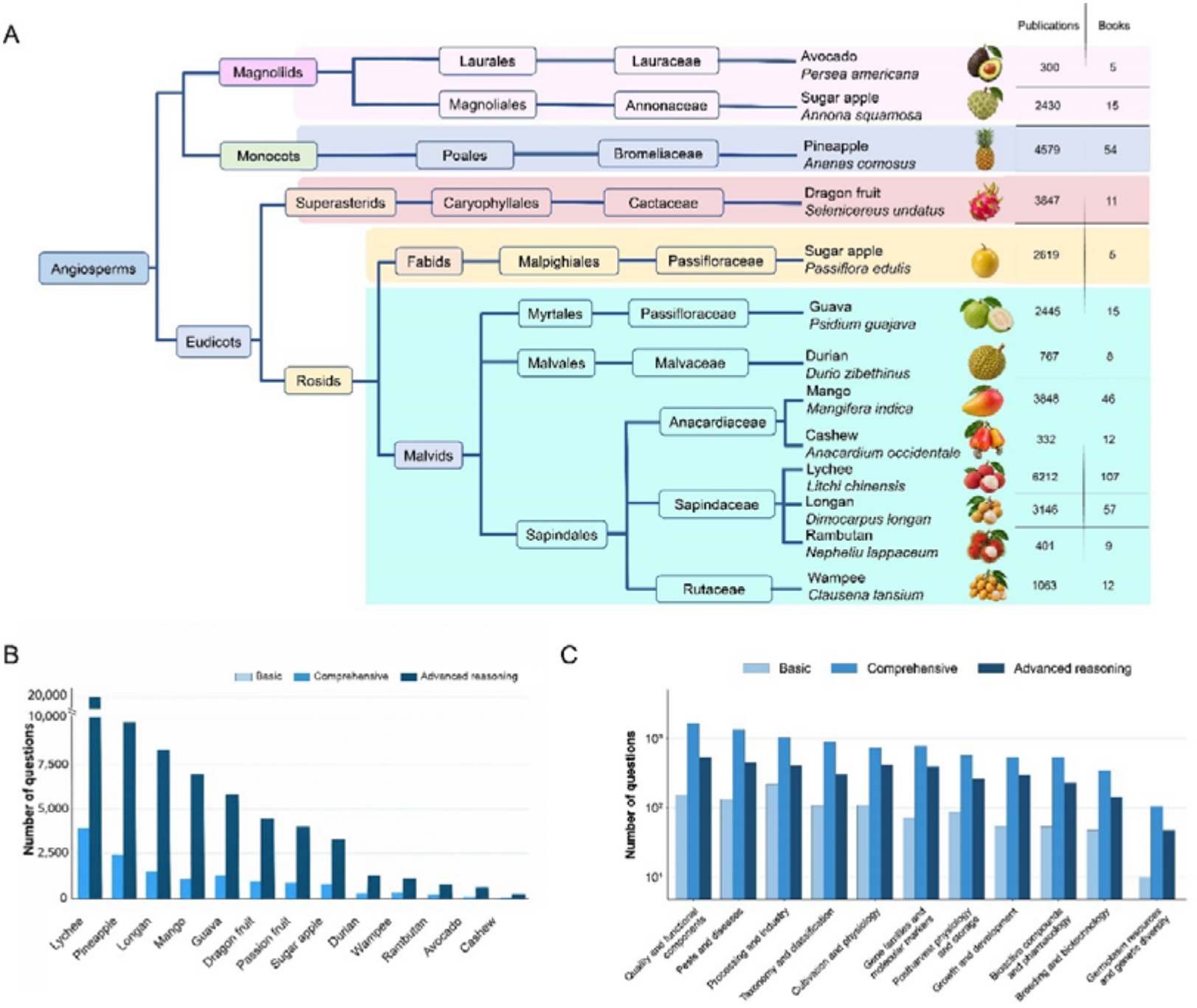
Taxonomic coverage and composition of the tropical fruit domain dataset. **(A)** Taxonomic relationships among the 13 tropical fruit species included in this study, together with the relative availability of publications and books for each species. The species span major angiosperm lineages, including magnoliids, monocots, and eudicots. **(B)** Distribution of questions among the 13 fruit species, categorized as basic, comprehensive, and advanced-reasoning questions. The discontinuous y-axis is used to accommodate the substantial variation in question numbers among species. **(C)** Distribution of questions across major thematic categories in tropical fruit research. Question numbers are shown on a logarithmic scale and grouped into basic, comprehensive, and advanced-reasoning levels.

The resources shown in Figure 2A comprise 31,989 publications and 356 books. Literature coverage follows a pronounced long-tail distribution. Lychee has the largest number of publications (6,212), followed by pineapple (4,579), mango (3,848), dragon fruit (3,847), and longan (3,146), whereas avocado (300), cashew (332), and rambutan (401) are comparatively underrepresented. Book coverage is also uneven, with lychee (107), longan (57), pineapple (54), and mango (46) accounting for a large proportion. These differences support the use of species-specific sampling weights, duplication control, and quality-prioritized mixing during training.

### 2.3 Hierarchical question data and thematic structure

Question-answer data for each crop were divided into basic, comprehensive, and advanced-reasoning levels (Figure 2B). Basic questions test terminology, taxonomy, trait definitions, and direct factual retrieval. Comprehensive questions require the integration of multiple publications, experimental conditions, or data types. Advanced questions require evidence-constrained mechanistic interpretation, hypothesis comparison, causal-chain analysis, or production decisions. Advanced-reasoning questions are most abundant, followed by comprehensive and basic questions, indicating that instruction-data construction emphasized cross-evidence and cross-level reasoning rather than the repetition of isolated facts. Question volume generally reflects resource availability, with larger collections for lychee, pineapple, longan, and mango.

At the thematic level (Figure 2C), books and other comprehensive resources contributed the largest number of questions. Specialized topics include processing materials, pests and diseases, genomics, breeding and cultivation, growth and development, ecology, stress responses, reviews, and functional genes. All three difficulty levels are represented across themes, with advanced reasoning predominating. This crop-by-theme-by-difficulty organization supports stratified sampling, capability diagnosis, error attribution, and the creation of question-level separated training and evaluation sets.

### 2.4 Knowledge graph and evidence-supported response generation

The structured knowledge layer contained 415,975 nodes connected through 579 relation types (Figure 3A). Its largest component comprised 413,062 gene identifiers imported from annotation databases, complemented by 2,860 gene symbols extracted from the literature. These molecular entities were linked to 13 species, 14 trait classes, 8 tissue classes, 10 disease categories and eight compound categories. The resulting graph therefore provides a genome-centered backbone while retaining the species, phenotype, tissue, disease and metabolite contexts needed to interpret gene-level evidence.

**Figure 3.**
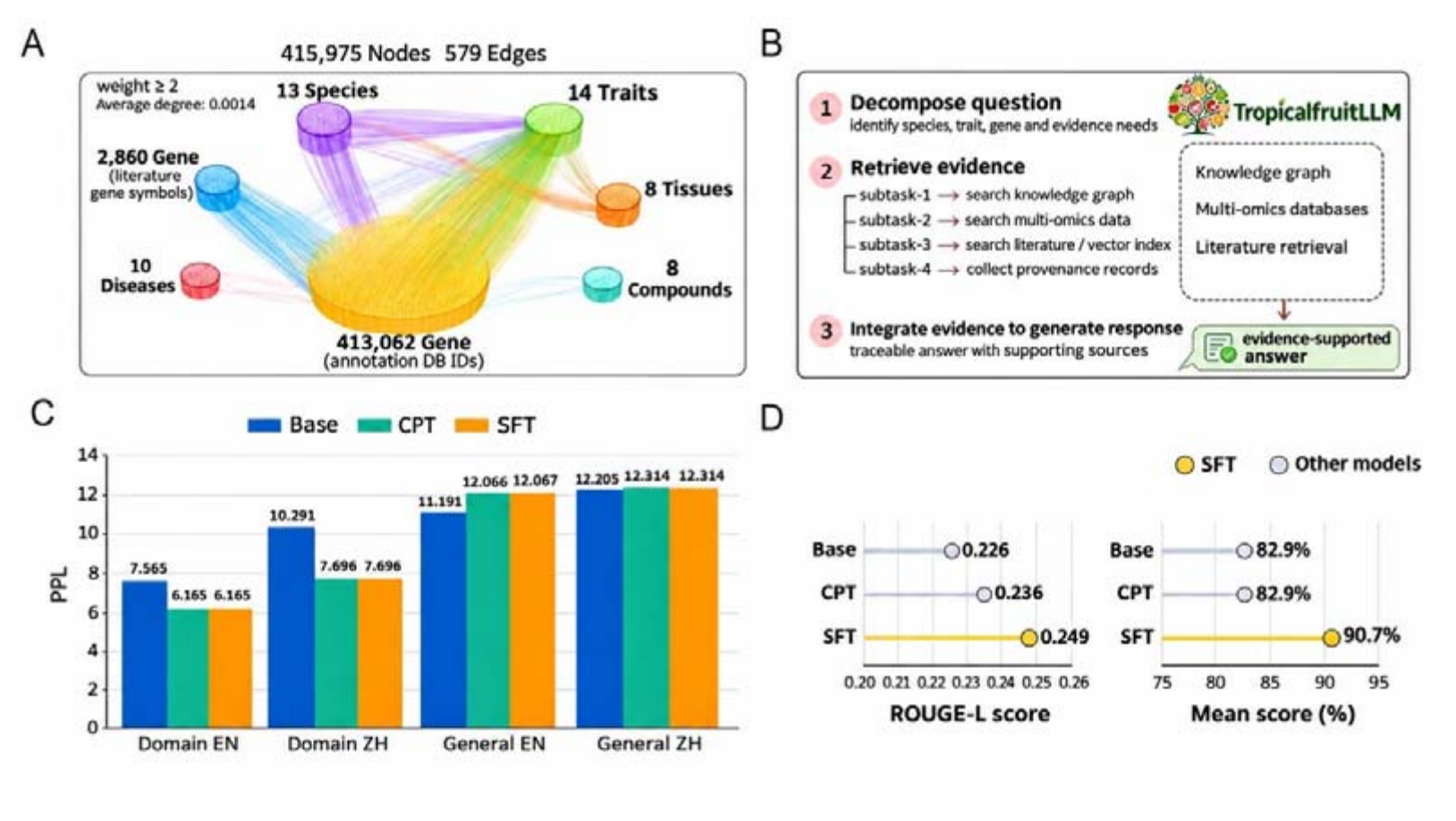
Overall framework and performance evaluation of TropicalfruitLLM. **(A)** Structure of the TropicalfruitLLM knowledge graph, showing relationships among species, traits, tissues, genes, diseases, and compounds. The graph contains 415,975 nodes and 579 edge types, with gene nodes constituting the largest component. **(B)** Evidence-supported question-answering framework, in which user queries are decomposed into specific information requirements, relevant evidence is retrieved from the knowledge graph, multi-omics databases, and scientific literature, and multi-source evidence is integrated to generate traceable answers with supporting sources. **(C)** Comparison of Base, CPT, and SFT models on English and Chinese domain-specific and general tasks, demonstrating the effects of continual pretraining and supervised fine-tuning on model performance. **(D)** Comparison of the three models using ROUGE-L and mean evaluation scores, with SFT achieving the highest performance on both metrics.

The structured layer was designed as a complementary evidence resource for an evidence-supported question-answering workflow (Figure 3B). In the current implementation, each query is normalized for species and terminology and evidence is retrieved through lexical and dense-vector indexes with provenance records retained for the returned passages. The model then integrates the supplied evidence to generate a traceable answer. The entity-relation knowledge graph and multi-omics resources have been constructed as supporting infrastructure, but they were not yet connected to the deployed end-to-end retrieval path evaluated in this study; Figure 3B therefore represents the target integrated architecture rather than the exact configuration used for the reported retrieval benchmark.

Continual pre-training substantially improved fit to the domain corpus (Figure 3C). English domain perplexity decreased from 7.565 for Base to 6.165 for CPT, and Chinese domain perplexity decreased from 10.291 to 7.696. This specialization was accompanied by modest increases on the general English and Chinese sets, from 11.191 to 12.066 and from 12.205 to 12.314, respectively. Supervised fine-tuning left these perplexity values essentially unchanged but improved task-oriented response quality: ROUGE-L increased from 0.226 for Base and 0.236 for CPT to 0.249 for SFT, while the mean response score increased from 82.9% for both Base and CPT to 90.7% for SFT (Figure 3D).

### 2.5 Knowledge coverage, retrieval effects and general-capability retention

Evaluation of the knowledge graph showed high entity coverage but more moderate relational coverage (Figure 4A). Node coverage reached 96.4%, whereas edge coverage was 57.0%. Species-identification relations were completely covered (100.0%), and pest-and-disease relations reached 83.3% (Figure 4B). Coverage was lower for physiology and biochemistry (61.9%), breeding and cultivars (58.8%), postharvest and storage (53.6%), cultivation management (52.5%) and nutritional quality (50.0%). Thus, the graph captured most benchmark entities but remained less complete for relations that require mechanistic, management or context-dependent links.

**Figure 4.**
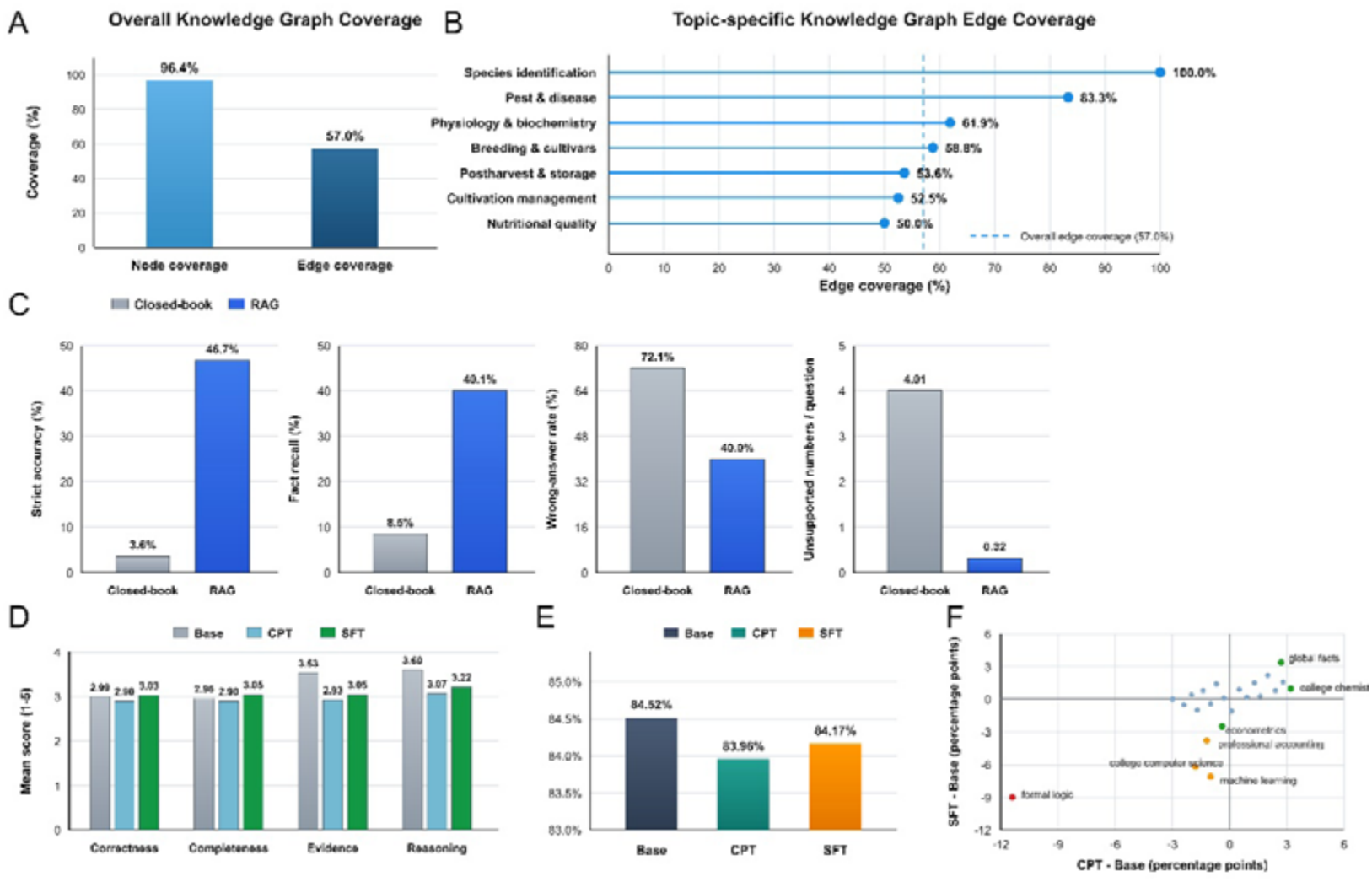
Knowledge graph coverage and evaluation results of the tropical fruit domain model. **(A)** Overall knowledge graph coverage, including node and edge coverage. **(B)** Topic-specific knowledge graph edge coverage across seven knowledge categories; the dashed line indicates the overall edge coverage. **(C)** Comparison between closed-book and retrieval-augmented generation (RAG) settings in strict accuracy, fact recall, wrong-answer rate, and unsupported numerical claims. **(D)** Mean scores of Base, CPT, and SFT models across correctness, completeness, evidence, and reasoning dimensions. **(E)** Overall MMLU accuracy of the three models. **(F)** Subject-level changes in MMLU accuracy relative to the Base model after CPT and SFT; labeled points indicate representative subjects with notable performance changes.

Supplying gold source passages markedly improved factual answering (Figure 4C), in line with journal reviews showing that retrieval-augmented systems can ground generation in external evidence (Amugongo et al., 2025; Wu et al., 2026). Relative to the closed-book setting, the evidence-supplied setting increased strict accuracy from 3.6% to 46.7% and fact recall from 8.5% to 40.1%. At the same time, the wrong-answer rate decreased from 72.1% to 40.0%, and unsupported numerical claims fell from 4.01 to 0.32 per question. These changes show that access to relevant evidence improved numerical grounding and answer restraint. However, because the benchmark supplied the reference passages directly, these results assess evidence-conditioned synthesis rather than the recall and ranking performance of the deployed retrieval system; strict correctness also remained below 50%. In the open-book evaluation, gold source passages were supplied directly. The resulting scores measure evidence-conditioned reading and synthesis under favorable evidence availability, not end-to-end retrieval accuracy, and should not be interpreted as deployment-level accuracy.

The training stages had different effects on answer quality (Figure 4D). SFT produced the highest correctness and completeness scores (3.03 and 3.05), compared with 2.99 and 2.96 for Base and 2.90 and 2.90 for CPT. Evidence and reasoning scores decreased after continual pre-training, from 3.53 and 3.60 for Base to 2.93 and 3.07 for CPT; SFT partially recovered these dimensions to 3.05 and 3.22 but did not fully restore the Base values. This pattern separates corpus adaptation from instruction alignment: the former improved domain fit, whereas the latter was required to translate domain knowledge into more complete and directly useful answers.

General MMLU accuracy was largely retained across training stages (Figure 4E). Accuracy was 84.52% for Base, 83.96% for CPT and 84.17% for SFT, corresponding to changes of less than one percentage point. Subject-level analysis nevertheless revealed localized regressions (Figure 4F), including formal logic, machine learning and professional accounting, alongside gains in subjects such as global facts and college chemistry. The small aggregate change therefore masked meaningful subject heterogeneity and supports reporting domain-level shifts in addition to a single overall average.

### 2.6 Performance across question scope, species and model families

On the evidence-supplied benchmark, SFT achieved the highest descriptive aggregate scores for both crop-specific and cross-species questions (Figure 5A). For individual questions, the mean total score increased from 79.9% for Base and 77.3% for CPT to 86.9% for SFT. For general cross-species questions, Base and CPT both scored 82.9%, whereas SFT reached 87.5%. The improvement was observed across both subsets. However, the two subsets were intentionally constructed for different purposes and had different difficulty distributions; their absolute scores should therefore not be interpreted as directly comparable estimates of the same capability. The benchmark contains 165 questions and is unevenly distributed across difficulty levels: crop-specific questions are dominated by easier items, whereas cross-species questions are dominated by harder items. The two subsets therefore assess different combinations of scope and difficulty and should not be treated as directly equivalent. Some species also contain relatively few questions, making species-level percentages sensitive to individual items.

**Figure 5.**
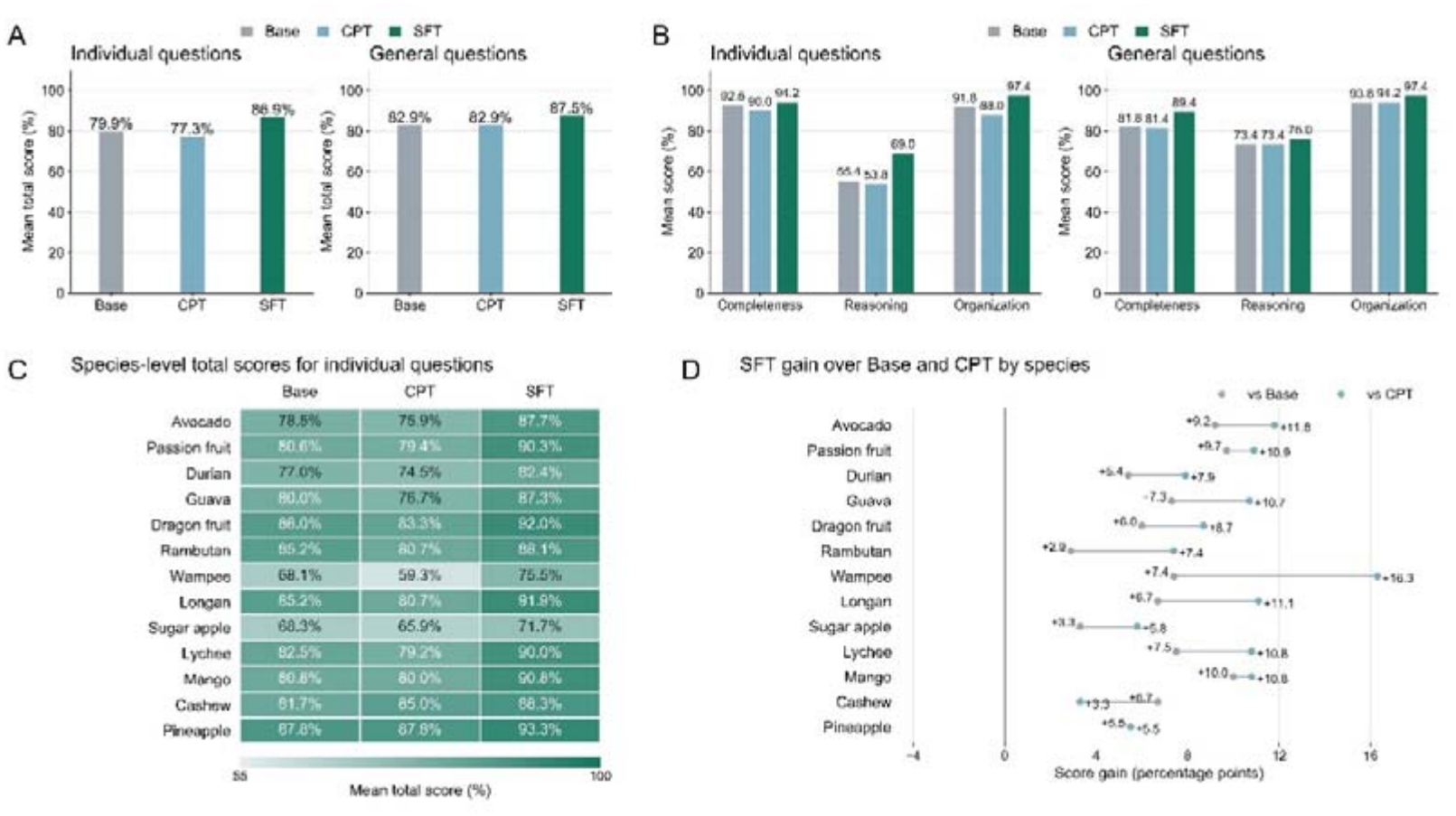
Evaluation of the Base, CPT, and SFT models. **(A)** Overall percentage-normalized scores on individual and general questions. **(B)** Percentage-normalized completeness, reasoning, and organization scores for the two question categories. **(C)** Species-level performance heatmap for individual questions across 13 tropical fruit species, with darker colors indicating higher scores. **(D)** Species-level improvements of SFT over Base and CPT, expressed as percentage-point differences. Overall, SFT achieved the best performance, with the most pronounced improvements in reasoning and for relatively challenging species.

Dimension-level results showed that reasoning remained the most difficult component (Figure 5B). On individual questions, SFT scored 94.2% for completeness, 69.0% for reasoning and 97.4% for organization, compared with 92.6%, 55.4% and 91.8% for Base. On general questions, SFT scored 89.4%, 76.0% and 97.4% for the same dimensions, exceeding Base (81.8%, 73.4% and 93.8%) and CPT (81.4%, 73.4% and 94.2%). The largest training-related gain on individual questions was therefore concentrated in reasoning, while organization was consistently strong.

Species-level analysis showed that SFT outperformed both Base and CPT for all 13 crops (Figure 5C, D). The highest SFT score was obtained for pineapple (93.3%), followed by dragon fruit (92.0%) and longan (91.9%), whereas sugar apple (71.7%) and wampee (75.5%) remained the most difficult species. The largest gain over CPT occurred for wampee (+16.3 percentage points), and gains above ten points were also observed for avocado, passion fruit, guava, longan, lychee and mango. In contrast, gains for rambutan and sugar apple were smaller, indicating that instruction tuning did not remove all species-specific limitations.

Cross-species factual analysis further distinguished the effects of continual pre-training and supervised fine-tuning (Figure 6). CPT underperformed Base on fact recall, numerical facts, the weakest-species score and the all-species pass measure, whereas SFT exceeded Base on the latter three measures and approximately matched Base on fact recall (Figure 6A). SFT also occupied the highest-groundedness region in the fact-recall-groundedness analysis, while Base and CPT had similar groundedness despite different recall (Figure 6B). Paired effects relative to Base showed negative CPT changes for fact recall and the weakest-species score, but a positive SFT change for groundedness (Figure 6C).

**Figure 6.**
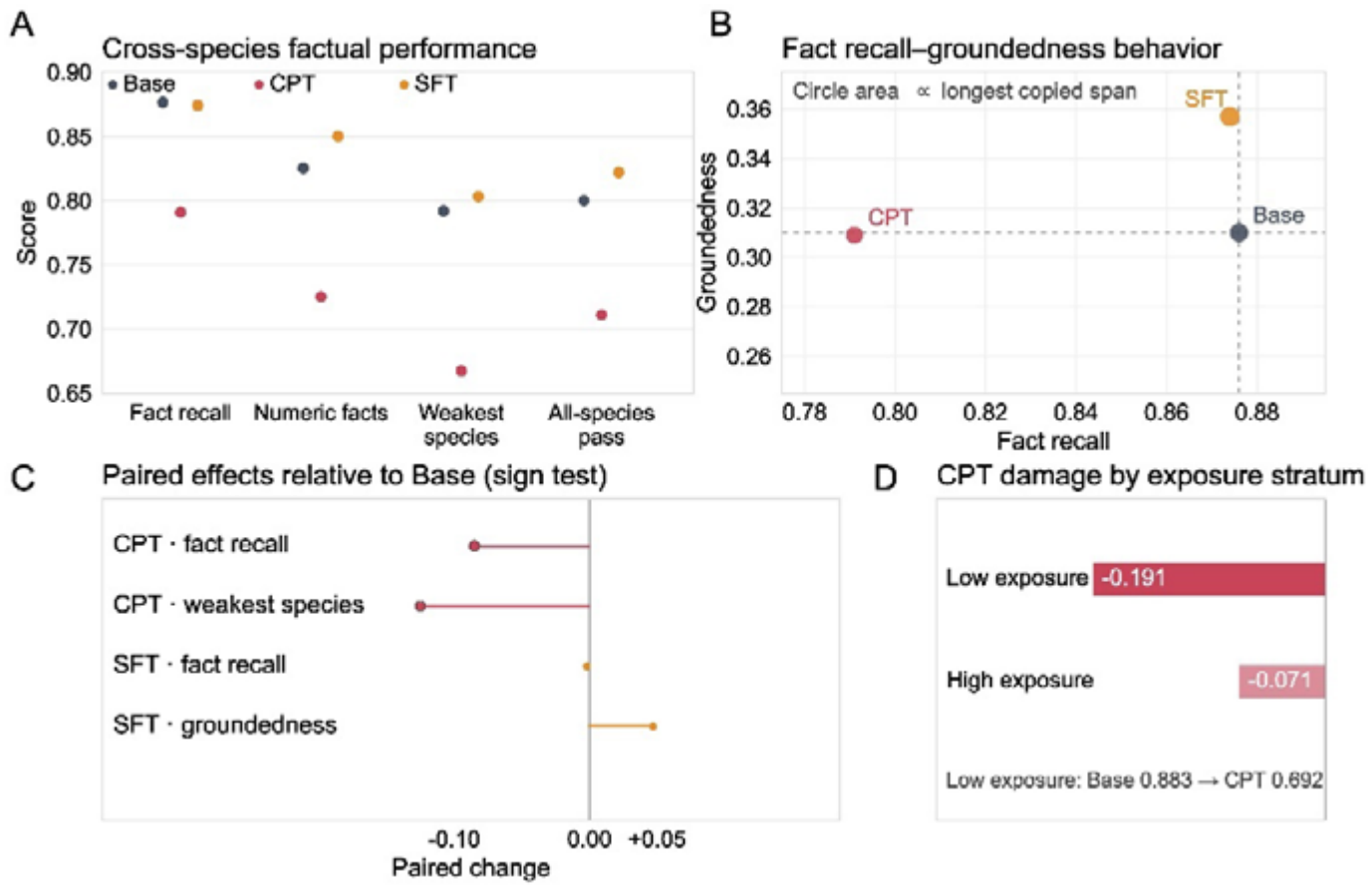
Cross-species performance of the Base, CPT, and SFT models. **(A)** Comparison of the three model stages in fact recall, numeric fact recall, weakest-species performance, and all-species pass rate. CPT underperformed the Base model across all four metrics, whereas SFT largely restored performance to the Base level and achieved slightly higher numeric fact recall and all-species pass rates. **(B)** Relationship between fact recall and groundedness. Circle area represents the longest continuous copied span in each response, and the dashed lines indicate the Base-model reference levels. CPT retained similar groundedness but showed substantially lower fact recall. SFT restored fact recall while achieving the highest groundedness, indicating stronger alignment with the provided evidence. **(C)** Question-level paired changes for CPT and SFT relative to the Base model, evaluated using sign tests. The vertical zero line indicates no change; negative and positive values indicate decreased and increased performance, respectively. CPT showed significant reductions in fact recall and weakest-species performance, whereas SFT restored fact recall to the Base level and showed a positive change in groundedness. **(D)** Effects of CPT across species-exposure strata. Relative to the Base model, CPT reduced fact recall by 0.191 for low-exposure species and by 0.071 for high-exposure species. In the low-exposure stratum, performance decreased from 0.883 to 0.692, indicating that the adverse effect of CPT was concentrated primarily among lower-resource species.

The effect of continual pre-training depended on corpus exposure (Figure 6D). The CPT decrease was larger in the low-exposure stratum (-0.191; Base 0.883 to CPT 0.692) than in the high-exposure stratum (-0.071). This exposure gradient suggests that repeated domain pre-training can preferentially reinforce well-represented species while weakening performance where evidence is sparse, making species balance an important consideration in corpus construction and checkpoint selection.

Descriptive comparison with general-purpose models showed differences in both model score and question scope (Figures S1 and S2). TropicalfruitLLM ranked first on the present benchmark for species-specific questions (90.6%), ahead of DeepSeek (87.1%) and Qwen (86.0%), and maintained a similar score on cross-species questions (90.2%). Its descriptive advantage over DeepSeek was greatest for species-specific reasoning (+12.4 percentage points), although DeepSeek retained an advantage in organization. Qwen showed the largest scope-dependent decline, decreasing from 86.0% on species-specific questions to 78.2% on cross-species questions. Across models, the cross-species benchmark produced greater descriptive separation in total score, completeness and organization, whereas species-specific questions produced the largest separation in reasoning. Because inferential statistics and confidence intervals are not reported, these differences should be interpreted as benchmark-specific descriptive results rather than proof of population-level superiority.

### 2.7 An Integrated Multi-Omics Knowledge Platform for Tropical Fruit Research

TropicalfruitLLM provides an integrated research environment for 13 economically and scientifically important tropical fruit species. Each species is represented by a dedicated intelligence profile that connects available genome assemblies with cultivar information, structural and functional annotations, transcriptomic experiments, expression evidence, regulatory information, genetic variation, and comparative relationships. This species-centered organization allows users to access multiple layers of biological evidence from a single entry point, thereby avoiding the fragmentation commonly encountered when genomic, transcriptomic, and functional data are distributed across independent repositories (https://www.tfruitllm.com/).

The database establishes direct connections between genome resources and their corresponding biological contexts. Genome assemblies are linked to cultivar or accession information, assembly-level metadata, gene annotations, and available downstream omics evidence. Transcriptomic studies are organized according to species and biological themes, including fruit development, tissue differentiation, biotic stress, abiotic stress, postharvest responses, and other experimental conditions. This organization enables researchers to identify relevant expression evidence without manually examining numerous independent sequencing records. Gene-level information can subsequently be interpreted in relation to functional annotations, biological pathways, expression patterns, regulatory evidence, and homologous relationships.

The litchi and longan profiles represent particularly comprehensive examples of the integrated framework. The litchi profile connects reference and cultivar genome assemblies with pangenomic information, structural variation, gene annotations, RNA-sequencing evidence, co-expression relationships, and small-RNA-associated regulatory information. The longan profile integrates cultivar-specific genome assemblies with structural annotations, transcriptomic evidence, gene-expression information, regulatory data, and comparative evidence from related species. By incorporating these data into unified species profiles, TropicalfruitLLM supports systematic investigation of cultivar diversity, fruit-development mechanisms, stress responses, regulatory networks, and economically important agronomic traits.

TropicalfruitLLM also provides a connected analytical workspace that supports sequence similarity searches, genome browsing, functional enrichment, pathway analysis, synteny exploration, homolog identification, and sequence retrieval. These tools are linked to the species profiles so that users can transition directly from database exploration to downstream analysis. For example, a candidate gene identified from an expression study can be examined in its genomic context, compared with homologs from other tropical fruit species, assigned to functional pathways, and evaluated using available regulatory and variation evidence. The platform therefore supports a continuous research workflow from data discovery to biological interpretation.

The comparative framework further facilitates cross-species investigation of conserved genes, lineage-specific genomic features, candidate regulatory mechanisms, and potentially convergent traits among tropical fruit crops. Integrating multiple evidence layers within a common framework makes it possible to prioritize candidate genes supported by concordant genomic, transcriptomic, functional, and comparative evidence. This capability is particularly relevant for investigating complex traits such as fruit quality, ripening, pigmentation, aroma formation, stress tolerance, disease resistance, flowering, and postharvest physiology.

Overall, TropicalfruitLLM transforms heterogeneous tropical fruit datasets into a connected and traceable knowledge system. The platform reduces the effort required to locate and reconcile evidence from different resources, improves the accessibility of tropical fruit multi-omics information, and provides a foundation for comparative genomics, candidate-gene prioritization, molecular breeding, and evidence-supported hypothesis generation. Its modular architecture also allows additional species, omics layers, analytical tools, and intelligent retrieval services to be incorporated as new datasets become available.

## Discussion

Recent advances in large language models (LLMs) have demonstrated considerable potential for biological knowledge integration, functional genomics, and hypothesis generation (Lam et al., 2024; Peng and Rajjou, 2024; Simon et al., 2024). PlantGPT and SeedLLM Rice have established important frameworks for integrating domain-specific language models with literature retrieval and structured biological knowledge (Zhang et al., 2025; Yang et al., 2025). Extending these advances beyond individual species, TropicalfruitLLM integrates specialized knowledge from 13 tropical and subtropical fruit crops within a unified framework. Considering the complex genomic architectures, diverse reproductive systems, and distinct biological characteristics of tropical fruit crops (Hu et al., 2022; Li et al., 2024; Ahmad et al., 2025), this multi-species framework represents an important step toward integrating fragmented biological knowledge. Unlike conventional databases that primarily organize information through predefined categories, TropicalfruitLLM combines natural language interaction with domain-specific knowledge, providing a more flexible approach to accessing and interpreting tropical fruit research.

Domain-specific training provides an effective foundation for transforming general-purpose LLMs into specialized scientific models. Previous studies on BioBERT, PubMedBERT, and BioGPT have demonstrated the advantages of domain-oriented pre-training for biological knowledge representation and scientific language understanding (Lee et al., 2020; Gu et al., 2022; Luo et al., 2022). Consistent with these findings, continual pre-training (CPT) improved the statistical fit of TropicalfruitLLM to domain-specific literature, whereas supervised fine-tuning (SFT) enhanced the organization, completeness, and contextual relevance of model responses. These complementary effects demonstrate the value of combining corpus-based knowledge acquisition with task-oriented instruction tuning (Qiu et al., 2020; Wang et al., 2023; Wang et al., 2025; Xi et al., 2025). The retention of general language modeling performance following domain adaptation further supports the feasibility of developing specialized agricultural LLMs while maintaining general linguistic capabilities. Together, these results provide a methodological reference for constructing domain-specific models for horticultural crops.

A distinctive contribution of TropicalfruitLLM is its multi-species knowledge organization, which provides opportunities for biological knowledge sharing across evolutionarily diverse fruit crops. Recent genome assemblies and comparative genomic studies have substantially expanded molecular resources for tropical fruit research (Feng et al., 2021; Feng et al., 2024; Yang et al., 2024; Chen et al., 2025). Comparative genomic platforms such as Phytozome, PLAZA, and Gramene, together with emerging genomic foundation models such as AgroNT, have demonstrated the value of cross-species biological information integration (Goodstein et al., 2012; Proost et al., 2015; Tello-Ruiz et al., 2021; Mendoza-Revilla et al., 2024). TropicalfruitLLM complements these approaches by organizing literature-derived knowledge within a shared natural language framework. Such integration provides a basis for comparing conserved and divergent biological processes, connecting findings from extensively studied crops with research questions in underexplored species, and facilitating the identification of potentially conserved regulatory mechanisms underlying fruit development, quality formation, and stress responses.

The incorporation of external scientific evidence represents another important advance in developing reliable agricultural LLMs. Hallucinations and unsupported numerical claims remain major concerns in scientific applications of language models (Alkaissi and McFarlane, 2023; Farquhar et al., 2024), while retrieval-augmented generation (RAG) provides an effective strategy for connecting model responses with external knowledge (Amugongo et al., 2025; Wu et al., 2026). In this study, the provision of gold reference passages improved factual recall and numerical grounding, demonstrating the value of high-quality evidence in supporting specialized biological question answering. These improvements are particularly relevant to tropical fruit research, where biological conclusions frequently depend on cultivar characteristics, developmental stages, environmental conditions, and experimental treatments. By combining domain-adapted language capabilities with accessible scientific evidence, TropicalfruitLLM provides a foundation for more informative, interpretable, and evidence-grounded scientific responses.

Beyond language modeling, the species-centered multi-omics platform and knowledge graph developed in this study provide complementary infrastructure for biological knowledge integration. Established resources such as Gene Ontology, UniProt, STRING, and InterPro have demonstrated the importance of standardized functional annotations and molecular relationships (Paysan-Lafosse et al., 2023; Szklarczyk et al., 2023; The Gene Ontology Consortium, 2023; The UniProt Consortium, 2023), while PlantTFDB, PlantRegMap, and ATTED-II provide valuable information on transcriptional regulation and gene co-expression (Jin et al., 2017; Obayashi et al., 2018; Tian et al., 2020). Building on knowledge graph methodologies and FAIR data principles (Hogan et al., 2021; Wang and Zhao, 2024; Wilkinson et al., 2016; Sansone et al., 2019), TropicalfruitLLM establishes complementary resources for organizing relationships among species, genes, traits, tissues, diseases, and compounds. This framework provides a foundation for connecting literature-derived knowledge with genomic, transcriptomic, and functional evidence, thereby expanding the potential applications of agricultural LLMs beyond conventional literature-based question answering.

The multidimensional evaluation framework developed in this study further contributes to the systematic assessment of agricultural LLMs. Previous studies have emphasized the importance of evaluating scientific models through factual accuracy, reasoning quality, and domain-specific tasks rather than relying exclusively on general language benchmarks (Singhal et al., 2023; Thirunavukarasu et al., 2023; Shang et al., 2025; Eldem and Eldem, 2026). By examining specialized knowledge, complex reasoning, evidence augmentation, knowledge graph coverage, multi-omics integration, cross-species generalization, and general capability retention, the present study provides a comprehensive framework for characterizing the capabilities and supporting resources of multi-species agricultural LLMs. Collectively, the integration of specialized language modeling, scientific literature, and structured biological resources offers new opportunities for candidate gene prioritization, comparative biological analysis, hypothesis generation, and molecular breeding research in tropical fruit crops.

Future development of TropicalfruitLLM should focus on expanding species-balanced training resources, strengthening mechanistic reasoning, and improving evidence interpretation and cross-species knowledge transfer. Larger and more representative benchmarks, independent expert assessments, and end-to-end retrieval evaluations will further establish its scientific reliability. In addition, integrating the knowledge graph and multi-omics resources directly into the deployed retrieval and reasoning workflow represents an important direction for extending model capabilities. The combination of specialized language models, structured biological knowledge, predictive models, and experimental validation may ultimately facilitate the transition from knowledge-based question answering toward intelligent research systems supporting tropical fruit biology and precision breeding.

## Materials and Methods

### 4.1 Species coverage and corpus assembly

The study covered thirteen tropical and subtropical fruit crops: avocado, sugar apple, pineapple, dragon fruit, passion fruit, guava, durian, mango, cashew, lychee, longan, rambutan and wampee.

For each crop a controlled vocabulary was built from Chinese names, English common names, scientific names and synonyms, and combined with terms for development, pests and diseases, abiotic stress, quality, breeding and postharvest biology. Records were retrieved from peer-reviewed publications, professional books, technical standards and agronomic production materials; each retained record kept its bibliographic metadata, persistent identifier, crop, theme and file provenance.

The assembled collection contained 31,989 publications and 356 books. After parsing, filtering, deduplication and document-level partitioning, the corpus used for continual pre-training comprised 1,178,708 training chunks and 60,167 validation chunks.

### 4.2 Normalisation, filtering and de-duplication

Parsed documents were converted to plain paragraph text. Deterministic filters removed layout artefacts-running headers and footers, reference-list fragments, pages carrying only an identifier or a URL-and encoding was normalised. Paragraphs shorter than a fixed length threshold were discarded, and the remaining paragraphs were kept as training units.

De-duplication was performed at file level on the MD5 digest of normalised content, so that identical documents stored under different file names were collapsed to one copy. Documents were then split 95:5 into training and validation partitions at the document level, so that paragraphs from one document never appear in both partitions. No model-based quality classifier, no stratified sampling and no re-weighting of low-resource crops were applied: the domain corpus entered continual pre-training in full. Exclusion reasons and counts were written to the preparation log to keep the pipeline auditable and reproducible.

### 4.3 Segmentation and partition integrity

Documents were segmented by natural paragraph boundaries. Overview and reference material were handled by the filters described in Section 4.2. No sliding window and no overlap between consecutive chunks was used, and adjacent paragraphs were not merged. Each chunk was linked to its document identifier, crop and source path.

Partitioning was done at the document level for continual pre-training. For supervised fine-tuning, the evaluation questions were verified to be disjoint from the fine-tuning data: exact and near-duplicate matching (normalised string identity; 6-gram Jaccard ≥ 0.5) between the 165 benchmark questions and the 200,000 fine-tuning records returned zero matches. Supporting passages for the open-book setting are drawn from the domain corpus by construction, so the guarantee we can make is question-level, not passage-level, isolation; this is stated explicitly in the limitations.

### 4.4 Continual pre-training and supervised fine-tuning

Continual pre-training started from the 27B-parameter Qwen3.5-series base checkpoint used in this project. Training used one epoch over the domain corpus with the learning rate, effective batch size, context length, optimiser, numerical precision and step count recorded in the training log.

The first supervised fine-tuning run used LoRA (Wang et al., 2025) on the exported domain checkpoint, learning rate 1e-4, one epoch, maximum sequence length 1024, per-device batch size 1 with gradient accumulation 16, over 200,000 instruction-answer pairs. The training file carried three fields only—instruction, input and output. Crop, theme, difficulty and uncertainty labels were introduced in the revised data release where 9,241 of 79,190 training records (11.7 %) are explicitly uncertainty-bearing answers; in the first release this share was 3.2 %.

### 4.5 Retrieval layer

The deployed retrieval layer indexes normalised chunks in two complementary structures: a lexical index (SQLite FTS5) and a dense vector index (FAISS) (Malkov et al., 2014). A query is first normalised for crop and terminology, then served by joint lexical and vector retrieval; candidate passages are de-duplicated at source level and returned together with their document identifier and position, and answers generated in retrieval mode must cite the supplied passages and state when the passages do not cover the question. The entity-relation knowledge graph and multi-omics platform were developed as separate supporting resources but were not connected to the deployed retrieval path evaluated in this study.

### 4.6 Benchmark construction and evaluation protocol

The benchmark contains 165 questions stratified by scope and difficulty: 120 crop-specific questions (99 easy, 20 medium, 1 hard) and 45 cross-species questions (38 hard, 6 medium, 1 easy) that require combining evidence from two or three sources. Each question carries a gold answer, a list of gold facts, and the source passages.

Each question was posed in two settings on the same prompt scaffold. In the closed-book setting no passage is supplied. In the open-book setting all source passages are supplied; the number of passages per question is one for crop-specific items and two or three for cross-species items.

Generation was greedy with thinking disabled, maximum 450 new tokens for the 165-question benchmark and 1500 new tokens for a 60-question subset used to test budget sensitivity.

Answers were scored by a single large-language-model judge (‘deepseek-chat’, temperature 0) on a fixed rubric of correctness, completeness, evidence use and reasoning (1-5 each) plus a verdict of strict / partial / wrong, where strict requires full coverage of the gold facts and no fabricated values; a separate semantic pass judged each gold fact as covered or not (bilingual tolerance, exact numeric agreement), and an answer counted as correct at ≥80 % fact coverage. Fabricated numeric values were counted by rule. Eight boundary cases were checked manually against the raw answers to confirm the judge’s behaviour.

Domain adaptation was measured as perplexity on fixed held-out domain validation sets separated by language. English domain perplexity decreased from 7.565 for Base to 6.165 for CPT, and Chinese domain perplexity decreased from 10.291 to 7.696. General-capability drift was assessed with fixed English and Chinese general validation sets and MMLU for the Base, CPT and SFT checkpoints.

### 4.7 Development of a Species-Centered Multi-Omics Knowledge Platform for Tropical Fruit Research

We developed TropicalfruitLLM as a species-centered multi-omics knowledge platform for tropical fruit research. Genome assemblies, gene annotations, transcriptomic datasets, expression profiles, genetic variation, regulatory information, functional annotations, and comparative genomic evidence were collected from public repositories and curated local datasets. All records were subjected to standardized quality control and metadata harmonization. Taxonomic names, genome assembly accessions, cultivar information, tissue types, developmental stages, treatments, experimental conditions, and evidence categories were normalized using controlled terminology. Heterogeneous datasets were subsequently organized using a unified data model that connects genomic and multi-omics evidence through species-, assembly-, study-, and gene-level identifiers, following FAIR data principles and established practices for interoperable scientific resources and biological knowledge bases (Goodstein et al., 2012; Berardini et al., 2015; Proost et al., 2015; Wilkinson et al., 2016; Jin et al., 2017; Obayashi et al., 2018; Sansone et al., 2019; Papatheodorou et al., 2020; Tian et al., 2020; Hogan et al., 2021; Howe et al., 2021; Tello-Ruiz et al., 2021; Paysan-Lafosse et al., 2023; Szklarczyk et al., 2023; The Gene Ontology Consortium, 2023; The UniProt Consortium, 2023). Biological information from different resources was incorporated directly into the corresponding species profiles instead of being maintained as separate source-specific collections. Record-level provenance and links to authoritative repositories were retained to support data traceability and scientific verification. The database was implemented as an English-language web platform with species-centered navigation, genome and transcriptome exploration, functional analysis tools, comparative genomics modules, and an evidence-oriented intelligent research interface.

## Author contributions

**Yibo Bai:** Writing – review & editing, Writing – original draft, Visualization, Software. **Chaochao Li:** Methodology, Formal analysis, Data curation. **Wei Zhang:** Methodology, Investigation. **Zeyuan Liu:** Methodology, Investigation. **Xiangnian Su:** Resources, Investigation. **Meng Li:** Investigation. **Xiaoning Zhang:** Resources, Investigation. **Guichen Ban:** Methodology. **Zhiguo Dang:** Validation. **Junhu He:** Visualization. **Shun Song:** Writing – review & editing, Investigation. **Yongfeng Zhou:** Writing – review & editing, Formal analysis, Supervision. **Yeyuan Chen:** Funding acquisition, Conceptualization. **Xinmin Tian:** Funding acquisition. **Jianfeng Huang:** Funding acquisition, Writing – original draft, Investigation.

## Supplemental figures

**Figure S1.**
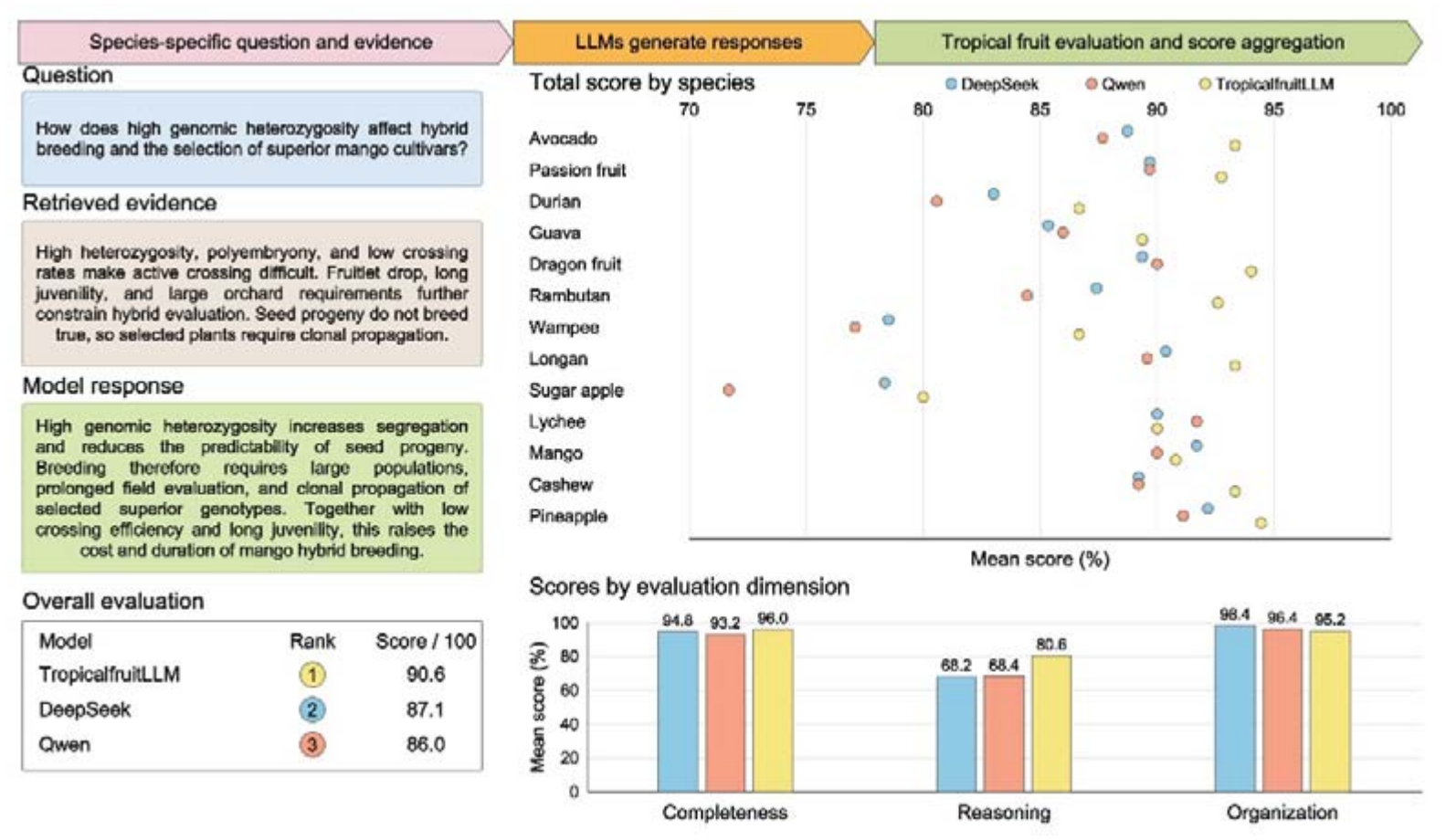
Example of a species-specific question and the evaluation of model responses. A mango-specific question concerning the effects of high genomic heterozygosity on hybrid breeding and the selection of superior cultivars is shown together with the retrieved supporting evidence and the model-generated response. This example illustrates how the model integrates species-specific biological knowledge and retrieved evidence to produce a focused answer that addresses practical breeding constraints. Model performance was further compared among TropicalfruitLLM, DeepSeek, and Qwen across 13 tropical fruit species using overall scores and three evaluation dimensions: completeness, reasoning, and organization. TropicalfruitLLM achieved the highest overall score and showed particularly strong performance in completeness and reasoning.

**Figure S2.**
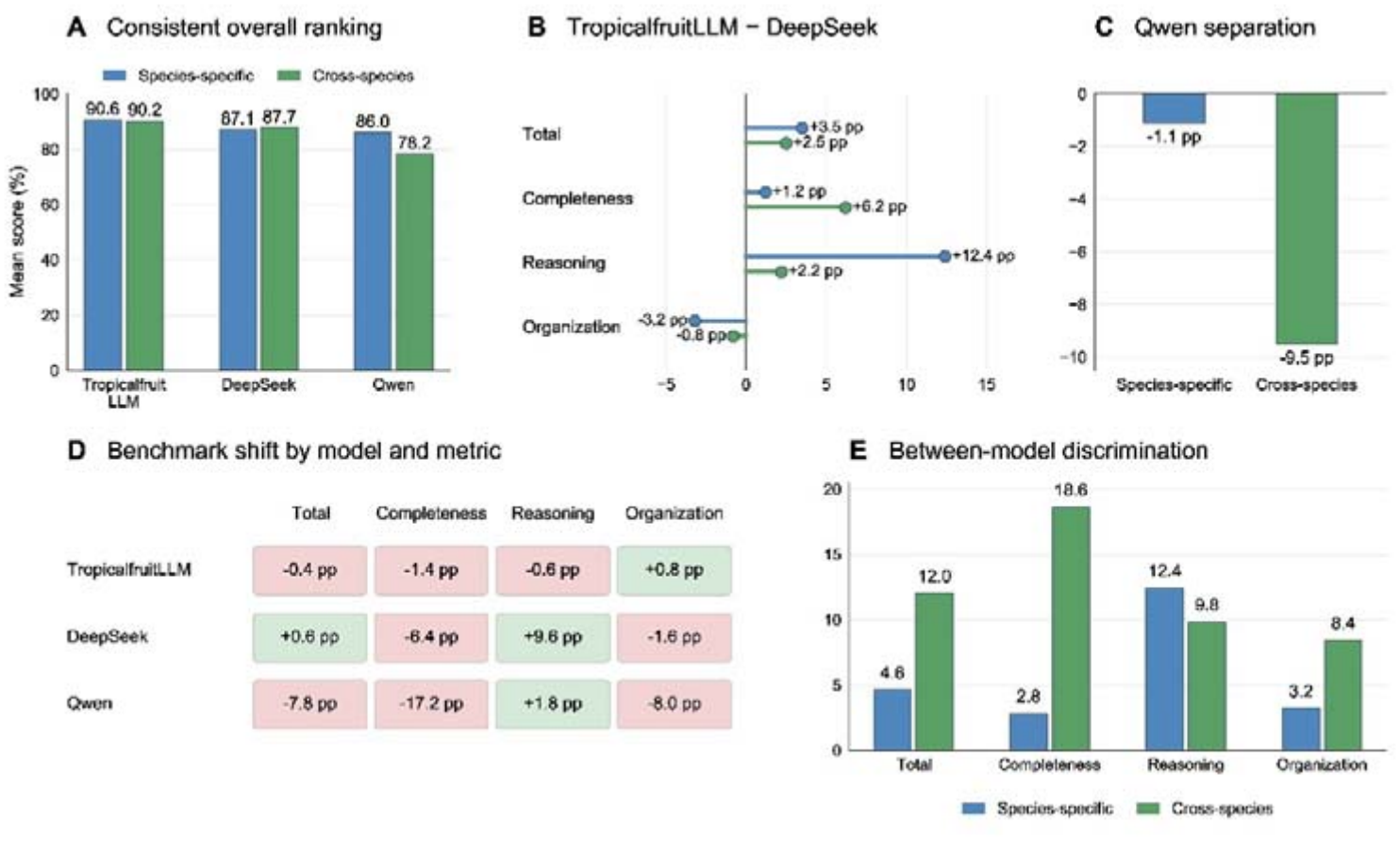
Cross-benchmark comparison of species-specific and cross-species evaluation results. **(A)** Percentage-scaled overall scores of the three models. Both benchmarks produced the same ranking: TropicalfruitLLM > DeepSeek > Qwen. **(B)** Score differences between TropicalfruitLLM and DeepSeek across overall score, completeness, reasoning, and organization. Positive values favor TropicalfruitLLM, whereas negative values favor DeepSeek. **(C)** Overall-score differences between Qwen and DeepSeek. Qwen trailed DeepSeek by only 1.1 percentage points on species-specific questions, but the gap increased to 9.5 percentage points on cross-species questions, indicating greater difficulty in integrating evidence across species and passages. **(D)** Changes in model performance from species-specific to cross-species questions. Positive values indicate improvement on the cross-species benchmark, whereas negative values indicate a decline. The largest decrease was observed in Qwen’s completeness score (−17.2 percentage points). **(E)** Between-model discrimination, defined as the difference between the highest and lowest model scores for each metric. Cross-species questions produced greater separation in overall score, completeness, and organization.

## References

Ahmad, B., Su, Y., Hao, Y., Razzaq, T., Arshad, R., Zhang, Y., Zhang, Y., Wang, X., Huang, G., Su, X., et al. (2025). Mango pangenome reveals dramatic impacts of reference bias on population genomic analyses. Hortic. Res. 12: uhaf166.

Alkaissi, H. and McFarlane, S.I. (2023). Artificial Hallucinations in ChatGPT: Implications in Scientific Writing. Cureus 15: e35179.

Amugongo, L.M., Mascheroni, P., Brooks, S., Doering, S., and Seidel, J. (2025). Retrieval augmented generation for large language models in healthcare: A systematic review. PLOS Digit. Health 4: e0000877.

Berardini, T.Z., Reiser, L., Li, D., Mezheritsky, Y., Muller, R., Strait, E., and Huala, E. (2015). The Arabidopsis Information Resource: Making and mining the gold standard annotated reference plant genome. Genesis 53: 474–485.

Chen, J., Li, F., Liu, J., Mao, Y., Gan, Z., Hu, H., Sabir, I.A., Khan, I., Chen, J., Chen, C., et al. (2025). Gap-free genome and efficient transcript purification system reveals the genomes diversity and chlorophyll degradation mechanism in pitaya. J. Integr. Plant Biol. 67: 1771–1786.

Eldem, A., and Eldem, H. (2026). The development and evaluation of agricultural question-answering systems based on large language models. Sci. Rep. 16: 5357.

Farquhar, S., Kossen, J., Kuhn, L., and Gal, Y. (2024). Detecting hallucinations in large language models using semantic entropy. Nature 630: 625–630.

Feng, C., Feng, C., Lin, X., Liu, S., Li, Y., and Kang, M. (2021). A chromosome-level genome assembly provides insights into ascorbic acid accumulation and fruit softening in guava (*Psidium guajava*). Plant Biotechnol. J. 19: 717–730.

Feng, J., Zhang, W., Chen, C., Liang, Y., Li, T., Wu, Y., Liu, H., Wu, J., Lin, W., Li, J., et al. (2024). The pineapple reference genome: Telomere-to-telomere assembly, manually curated annotation, and comparative analysis. J. Integr. Plant Biol. 66: 2208–2225.

Gilson, A., Safranek, C.W., Huang, T., Socrates, V., Chi, L., Taylor, R.A., and Chartash, D. (2023). How Does ChatGPT Perform on the United States Medical Licensing Examination? The Implications of Large Language Models for Medical Education and Knowledge Assessment. JMIR Med. Educ. 9: e45312.

Goodstein, D.M., Shu, S., Howson, R., Neupane, R., Hayes, R.D., Fazo, J., Mitros, T., Dirks, W., Hellsten, U., Putnam, N., et al. (2012). Phytozome: a comparative platform for green plant genomics. Nucleic Acids Res. 40: D1178–D1186.

Gu, Y., Tinn, R., Cheng, H., Lucas, M., Usuyama, N., Liu, X., Naumann, T., Gao, J., and Poon, H. (2022). Domain-Specific Language Model Pretraining for Biomedical Natural Language Processing. ACM Trans. Comput. Healthc. 3: 2:1–2:23.

Hogan, A., Blomqvist, E., Cochez, M., D’Amato, C., de Melo, G., Gutierrez, C., Kirrane, S., Gayo, J.E.L., Navigli, R., Neumaier, S., et al. (2021). Knowledge Graphs. ACM Comput. Surv. 54: 71:1–71:37.

Howe, K.L., Achuthan, P., Allen, J., Allen, J., Alvarez-Jarreta, J., Amode, M.R., Armean, I.M., Azov, A.G., Bennett, R., Bhai, J., et al. (2021). Ensembl 2021. Nucleic Acids Res. 49: D884–D891.

Hu, G., Feng, J., Xiang, X., Wang, J., Salojärvi, J., Liu, C., Wu, Z., Zhang, J., Liang, X., Jiang, Z., et al. (2022). Two divergent haplotypes from a highly heterozygous lychee genome suggest independent domestication events for early and late-maturing cultivars. Nat. Genet. 54: 73–83.

Jin, J., Tian, F., Yang, D.C., Meng, Y.Q., Kong, L., Luo, J., and Gao, G. (2017). PlantTFDB 4.0: toward a central hub for transcription factors and regulatory interactions in plants. Nucleic Acids Res. 45: D1040–D1045.

Lam, H.Y.I., Ong, X.E., and Mutwil, M. (2024). Large language models in plant biology. Trends Plant Sci. 29: 1145–1155.

Lee, J., Yoon, W., Kim, S., Kim, D., Kim, S., So, C.H., and Kang, J. (2020). BioBERT: a pre-trained biomedical language representation model for biomedical text mining. Bioinformatics 36: 1234–1240.

Li, W.W., Chen, X., Yu, J.N., and Zhu, Y.X. (2024). Upgraded durian genome reveals the role of chromosome reshuffling during ancestral karyotype evolution, lignin biosynthesis regulation, and stress tolerance. Sci. China Life Sci. 67: 1266–1279.

Lin, T., Wang, Y., Liu, X., and Qiu, X. (2022). A survey of transformers. AI Open 3: 111–132.

Lu, Z., Liao, L., Sun, J., Hu, B., Fu, J., Hu, G., Yuan, T., Yang, K., Huang, Y., Zhang, W., et al. (2026). *ClPH4-like* coordinately regulates citric acid and anthocyanin accumulation in purple wampee. Hortic. Res. 13: uhag182.

Luo, R., Sun, L., Xia, Y., Qin, T., Zhang, S., Poon, H., and Liu, T.Y. (2022). BioGPT: generative pre-trained transformer for biomedical text generation and mining. Brief. Bioinform. 23: bbac409.

Malkov, Y.A., Ponomarenko, A., Logvinov, A., and Krylov, V. (2014). Approximate nearest neighbor algorithm based on navigable small world graphs. Inf. Syst. 45: 61–68.

Mendoza-Revilla, J., Trop, E., Gonzalez, L., Roller, M., Dalla-Torre, H., de Almeida, B.P., Richard, G., Caton, J., Lopez Carranza, N., Skwark, M., et al. (2024). A foundational large language model for edible plant genomes. Commun. Biol. 7: 835.

Moor, M., Banerjee, O., Abad, Z.S.H., Krumholz, H.M., Leskovec, J., Topol, E.J., and Rajpurkar, P. (2023). Foundation models for generalist medical artificial intelligence. Nature 616: 259–265.

Obayashi, T., Aoki, Y., Tadaka, S., Kagaya, Y., and Kinoshita, K. (2018). ATTED-II in 2018: A plant coexpression database based on investigation of the statistical property of the mutual rank index. Plant Cell Physiol. 59: e3.

Papatheodorou, I., Moreno, P., Manning, J., Muñoz-Pomer Fuentes, A., George, N., Fexova, S., Fonseca, N.A., Füllgrabe, A., Green, M., Huang, N., et al. (2020). Expression Atlas update: from tissues to single cells. Nucleic Acids Res. 48: D77–D83.

Paysan-Lafosse, T., Blum, M., Chuguransky, S., Grego, T., Pinto, B.L., Salazar, G.A., Bileschi, M.L., Bork, P., Bridge, A., Colwell, L., et al. (2023). InterPro in 2022. Nucleic Acids Res. 51: D418–D427.

Peng, S., and Rajjou, L. (2024). Advancing plant biology through deep learning-powered natural language processing. Plant Cell Rep. 43: 208.

Proost, S., Van Bel, M., Vaneechoutte, D., Van de Peer, Y., Inzé, D., Mueller-Roeber, B., and Vandepoele, K. (2015). PLAZA 3.0: an access point for plant comparative genomics. Nucleic Acids Res. 43: D974–D981.

Qiu, X., Sun, T., Xu, Y., Shao, Y., Dai, N., and Huang, X. (2020). Pre-trained models for natural language processing: A survey. Sci. China Technol. Sci. 63: 1872–1897.

Sansone, S.A., McQuilton, P., Rocca-Serra, P., Gonzalez-Beltran, A., Izzo, M., Lister, A.L., Thurston, M., and FAIRsharing Community (2019). FAIRsharing as a community approach to standards, repositories and policies. Nat. Biotechnol. 37: 358–367.

Savadi, S., Muralidhara, B.M., Godwin, J., Adiga, J.D., Mohana, G.S., Eradasappa, E., Shamsudheen, M., and Karun, A. (2022). De novo assembly and characterization of the draft genome of the cashew (*Anacardium occidentale* L.). Sci. Rep. 12: 18187.

Shang, X., Liao, X., Ji, Z., and Hou, W. (2025). Benchmarking large language models for genomic knowledge with GeneTuring. Brief. Bioinform. 26: bbaf492.

Simon, E., Swanson, K., and Zou, J. (2024). Language models for biological research: a primer. Nat. Methods 21: 1422–1429.

Singhal, K., Azizi, S., Tu, T., Mahdavi, S.S., Wei, J., Chung, H.W., Scales, N., Tanwani, A., Cole-Lewis, H., Pfohl, S., et al. (2023). Large language models encode clinical knowledge. Nature 620: 172–180.

Szklarczyk, D., Kirsch, R., Koutrouli, M., Nastou, K., Mehryary, F., Hachilif, R., Gable, A.L., Fang, T., Doncheva, N.T., Pyysalo, S., et al. (2023). The STRING database in 2023: protein-protein association networks and functional enrichment analyses for any sequenced genome of interest. Nucleic Acids Res. 51: D638–D646.

Talaviya, T., Shah, D., Patel, N., Yagnik, H., and Shah, M. (2020). Implementation of artificial intelligence in agriculture for optimisation of irrigation and application of pesticides and herbicides. Artif. Intell. Agric. 4: 58–73.

Tang, G., Chen, G., Ke, J., Wang, J., Zhang, D., Liu, D., Huang, J., Zeng, S., Liao, M., Wei, X., et al. (2023). The *Annona montana* genome reveals the development and flavor formation in mountain soursop fruit. Ornam. Plant Res. 3: 14.

Tello-Ruiz, M.K., Naithani, S., Gupta, P., Olson, A., Wei, S., Preece, J., Jiao, Y., Wang, B., Chougule, K., Garg, P., et al. (2021). Gramene 2021: harnessing the power of comparative genomics and pathways for plant research. Nucleic Acids Res. 49: D1452–D1463.

The Gene Ontology Consortium (2023). The Gene Ontology knowledgebase in 2023. Genetics 224: iyad031.

The UniProt Consortium (2023). UniProt: the Universal Protein Knowledgebase in 2023. Nucleic Acids Res. 51: D523–D531.

Thirunavukarasu, A.J., Ting, D.S.J., Elangovan, K., Gutierrez, L., Tan, T.F., and Ting, D.S.W. (2023). Large language models in medicine. Nat. Med. 29: 1930–1940.

Tian, F., Yang, D.C., Meng, Y.Q., Jin, J., and Gao, G. (2020). PlantRegMap: charting functional regulatory maps in plants. Nucleic Acids Res. 48: D1104–D1113.

Wang, H., and Zhao, R. (2024). Knowledge graph of agricultural engineering technology based on large language model. Displays 85: 102820.

Wang, H., Fu, T., Du, Y., Gao, W., Huang, K., Liu, Z., Chandak, P., Liu, S., Van Katwyk, P., Deac, A., et al. (2023). Scientific discovery in the age of artificial intelligence. Nature 620: 47–60.

Wang, L., Chen, S., Jiang, L., Pan, S., Cai, R., Yang, S., and Yang, F. (2025). Parameter-efficient fine-tuning in large language models: a survey of methodologies. Artif. Intell. Rev. 58: 227.

Wilkinson, M.D., Dumontier, M., Aalbersberg, I.J., Appleton, G., Axton, M., Baak, A., Blomberg, N., Boiten, J.W., da Silva Santos, L.B., Bourne, P.E., et al. (2016). The FAIR Guiding Principles for scientific data management and stewardship. Sci. Data 3: 160018.

Wu, S., Xiong, Y., Cui, Y., Wu, H., Chen, C., Yuan, Y., Huang, L., Liu, X., Kuo, T.W., Guan, N., et al. (2026). Retrieval-augmented generation for natural language processing: a survey. Artif. Intell. Rev. 59: 192.

Xi, Z., Chen, W., Guo, X., He, W., Ding, Y., Hong, B., Zhang, M., Wang, J., Jin, S., Zhou, E., et al. (2025). The rise and potential of large language model based agents: a survey. Sci. China Inf. Sci. 68: 121101.

Xia, Z., Huang, D., Zhang, S., Wang, W., Ma, F., Wu, B., Xu, Y., Xu, B., Chen, D., Zou, M., et al. (2021). Chromosome-scale genome assembly provides insights into the evolution and flavor synthesis of passion fruit (*Passiflora edulis* Sims). Hortic. Res. 8: 14.

Yang, F., Kong, H., Ying, J., Chen, Z., Luo, T., Jiang, W., Yuan, Z., Wang, Z., Ma, Z., Wang, S., et al. (2025). SeedLLM Rice: A large language model integrated with rice biological knowledge graph. Mol. Plant 18: 1118–1129.

Yang, T., Cai, Y., Huang, T., Yang, D., Yang, X., Yin, X., Zhang, C., Yang, Y., and Yang, Y. (2024). A telomere-to-telomere gap-free reference genome assembly of avocado provides useful resources for identifying genes related to fatty acid biosynthesis and disease resistance. Hortic. Res. 11: uhae119.

Zhang, R., Wang, Y., Yang, W., Wen, J., Liu, W., Zhi, S., Li, G., Chai, N., Huang, J., Xie, Y., et al. (2025). PlantGPT: An Arabidopsis-Based Intelligent Agent that Answers Questions about Plant Functional Genomics. Adv. Sci. 12: e03926.

Zhang, W., Lin, J., Li, J., Zheng, S., Zhang, X., Chen, S., Ma, X., Dong, F., Jia, H., Xu, X., et al. (2021). Rambutan genome revealed gene networks for spine formation and aril development. Plant J. 108: 1037–1052.

Zhao, G., Jiang, F., Hu, W., Zhang, J., Wang, W., Tu, S., Wang, B., Zhang, Q., Mei, J., Lin, L., et al. (2026). Improved Longan Genome Assembly Reveals Insights Into Flowering Mechanisms. Plant Biotechnol. J. 24: 1678–1696.

